# Herbal medicine knowledge-guided representation learning identifies botanical modulators of PD-L1 blockade

**DOI:** 10.64898/2026.12.09.772751

**Authors:** Zhihao Zhang, Rui Liu, Wenke Xu, Jingyi Zhang, Lianye Peng, Yinnan Zhang, Xinliang Sun, Desong Kong, Ninghua Tan, Yun Tang, Xiao Gan, Jing Tang, Yinyin Wang

## Abstract

Immune checkpoint blockade has transformed cancer treatment, yet durable responses remain limited by tumor heterogeneity and immune variability. Herbal medicines hold potential to work as immune-modulating adjuncts, but their rational combination with PD-1/PD-L1 antibodies is hindered by the lack of computational representations that can place multi-component herbs and single drugs in a shared pharmacological space. Here, we develop HerbNetSpace, a knowledge-guided representation learning framework that integrates herb-target, drug-target, disease-gene, protein-protein interaction, and semantic similarity relationships into a unified herb-drug-disease embedding space. The drug combination prediction model based on HerbNetSpace representation outperforms existing biomedical models (such as Biolink, BioLORD, and SapBERT). Applied to PD-L1 blockade, the model prioritized Cuscuta chinensis as a potential combination with atezolizumab to improve the drug sensitivity. In a syngeneic lung cancer model, Cuscuta enhanced the antitumor effect of anti-PD-L1 therapy without direct cytotoxicity toward tumor cells. Single-cell virtual perturbation analysis linked this synergy to antigen-presentation-associated stromal remodeling, and flow cytometry confirmed increased tumor-infiltrating CD11b^+^ cells and CD8^+^ T cells. Additionally, retrospective real-world validation on 17,318 patients with cancer and 235,547 clinical records confirmed the clinical benefit and safety of the combination of atezolizumab and Cuscuta chinensis. These findings establish a generalizable framework for interpretable botanical drug discovery and provide a rational route for designing immune checkpoint combinations with botanical medicines.

## Introduction

Immune checkpoint blockade, particularly antibodies targeting the PD-1/PD-L1 axis, has reshaped the clinical management of multiple cancers ^1,2^. However, a substantial fraction of patients either fails to respond or develops incomplete and transient responses, reflecting the strong dependence of immunotherapy efficacy on tumor-intrinsic programs, stromal states, and immune-cell composition ^3^.

Recently, many reports have shown that responses to PD-1/PD-L1 antibodies may vary across patients, depending on their heterogeneous cellular conditions. For instance, in non-small cell lung cancer (NSCLC), therapeutic efficacy is predominantly driven by blocking PD-L1 expression on tumor cells ^4^. In contrast, in metastatic urothelial carcinoma, the response is more closely associated with PD-L1 status on infiltrating immune cells rather than on tumor cells themselves ^5^. More recently, in renal cell carcinoma (RCC) and melanoma, effective treatment has been shown to rely critically on dendritic cells, in which PD-L1 blockade facilitates T cell priming ^6^. More importantly, combining chemotherapy or targeted agents with PD-1/PD-L1 antibodies may enhance antitumor immunity and overcome resistance mechanisms inherent to monotherapy. For example, in NSCLC, combining chemotherapy with PD-1 blockade induces immunogenic cell death, releasing antigens that prime T cells ^7^. Similarly, in hepatocellular carcinoma, the addition of VEGF inhibitors (such as bevacizumab) to anti-PD-L1 therapy normalizes tumor vasculature, thereby facilitating efficient immune cell infiltration ^8^. Furthermore, in ovarian cancer, the combination of PARP inhibitors (such as olaparib) and PD-L1 blockade has demonstrated promising synergistic antitumor activity, offering a potential chemotherapy-free treatment option for patients ^9^.

Despite these findings, the importance of herbal medicines has not been emphasized, even though many of these medicines have been reported to have clear effects on our immune system. TCM has been playing a critical role in the overall cancer prevention and therapeutic strategies by improving the immunity system and mitigating the adverse effects of radiotherapy and chemotherapy ^10,11^. Their pharmacological actions are typically distributed across many ingredients, targets, and pathways ^12–17^, a property that may be valuable for remodeling complex tumor microenvironments but also makes it difficult to integrate into existing drug-combination models ^18–21^. For instance, Ginsenoside Rg3, a key component of *Panax ginseng*, has been shown to repress tumor growth by remodeling the immune microenvironment and downregulating PD-L1 expression ^22^. Similarly, Shikonin, derived from *Lithospermum erythrorhizon*, can induce immunogenic cell death (ICD) and activate dendritic cells, thereby turning ‘cold’ tumors into ‘hot’ ones suitable for immunotherapy ^23^. These findings suggest a potential association between herbal medicine and PD-1/PD-L1 antibodies, as both are immune-related. Our findings provided a novel insight into the clinical drug combination, highlighting herbal medicines as an important food-based alternative therapy. Many clinical studies have shown that the administration of Traditional Chinese Medicine (TCM) is significantly associated with prolonged overall survival (OS) in patients with advanced breast cancer ^24^. Furthermore, specific herbal preparations, such as Kanglaite Injection, have been clinically confirmed to enhance objective tumor response rates (ORR) and improve patients’ performance status ^25^. Similarly, sesquiterpene lactones isolated from *Inula japonica* have been shown to significantly inhibit pancreatic cancer progression and metastasis, thereby preventing tumor recurrence ^26^.

Combination strategies are therefore central to improving response rates and durability ^27^, yet the rational discovery of new partners remains challenging, especially when the candidate partner is a multi-component botanical medicine rather than a conventional single-target drug ^28–30^. Most computational frameworks for combination therapy rely on chemical fingerprints, drug-target profiles, transcriptomic perturbations or knowledge-graph embeddings of single drugs^31^. These representations do not naturally encode herbs as pharmacological entities and often fragment botanical medicines into isolated ingredients, thereby losing information about multi-component synergy, clinical co-prescription patterns and higher-order therapeutic similarity. Biomedical knowledge graphs provide an opportunity to bridge this representation gap^32–39^. By integrating molecular interactions, drug and disease ontologies, disease-gene associations, and semantic relationships, knowledge-graph representation learning can capture both local target-level connectivity and global pharmacological context^40–45^. However, a unified representation that jointly embeds herbal medicines, single drugs, and diseases ^17,46,47^, while remaining useful for combination prediction and mechanistic interpretation, has not been established ^48,49^. This gap is particularly important for immune checkpoint therapy, where botanical medicines may influence both systemic immunity and the local tumor microenvironment.

Here, we present HerbNetSpace, a knowledge-guided representation learning framework that places herbs, drugs, and diseases into a shared pharmacological space. HerbNetSpace uses semantic-guided random walks over an integrated biomedical knowledge graph and learns node embeddings that can be transferred to drug-combination prediction, botanical disease repositioning, and mechanism interpretation. We first benchmark the model against molecular fingerprints, graph-embedding methods, and biomedical language-model representations. We then apply HerbNetSpace to identify botanical partners for atezolizumab and experimentally validate Cuscuta chinensis as a synergistic enhancer of anti-PD-L1 therapy in lung cancer. HerbNetSpace offers a novel unified representation that could advance the discovery of drug-herb combination, especially for PD-L1 blockade

## Results

### HerbNetSpace bridges herbal and single-drug pharmacology in a unified representation space

We designed HerbNetSpace (HNS) to bridges the pharmacological gap between herbal medicines and single drugs as comparable pharmacological entities. The framework integrates herb-target, drug-target, disease-gene, protein-protein interaction and semantic similarity relationships into a heterogeneous biomedical knowledge graph (**Fig. 1**). The graph contains 1,140 herbs, 1,321 drugs, 747 diseases and 11,971 genes, including 612,204 herb-target, 7,060 drug-gene and 23,596 disease-gene associations, together with 385,692 experimentally validated protein-protein interactions. Drug and disease semantic relationships are derived from hierarchical ontologies such as ATC, MeSH, and related disease trees, whereas herb-herb semantic relationships are inferred from clinical co-prescription patterns, reflecting the assumption that herbs frequently used together in traditional formulas tend to share therapeutic functions (**Fig. S1**).

**Fig. 1.**
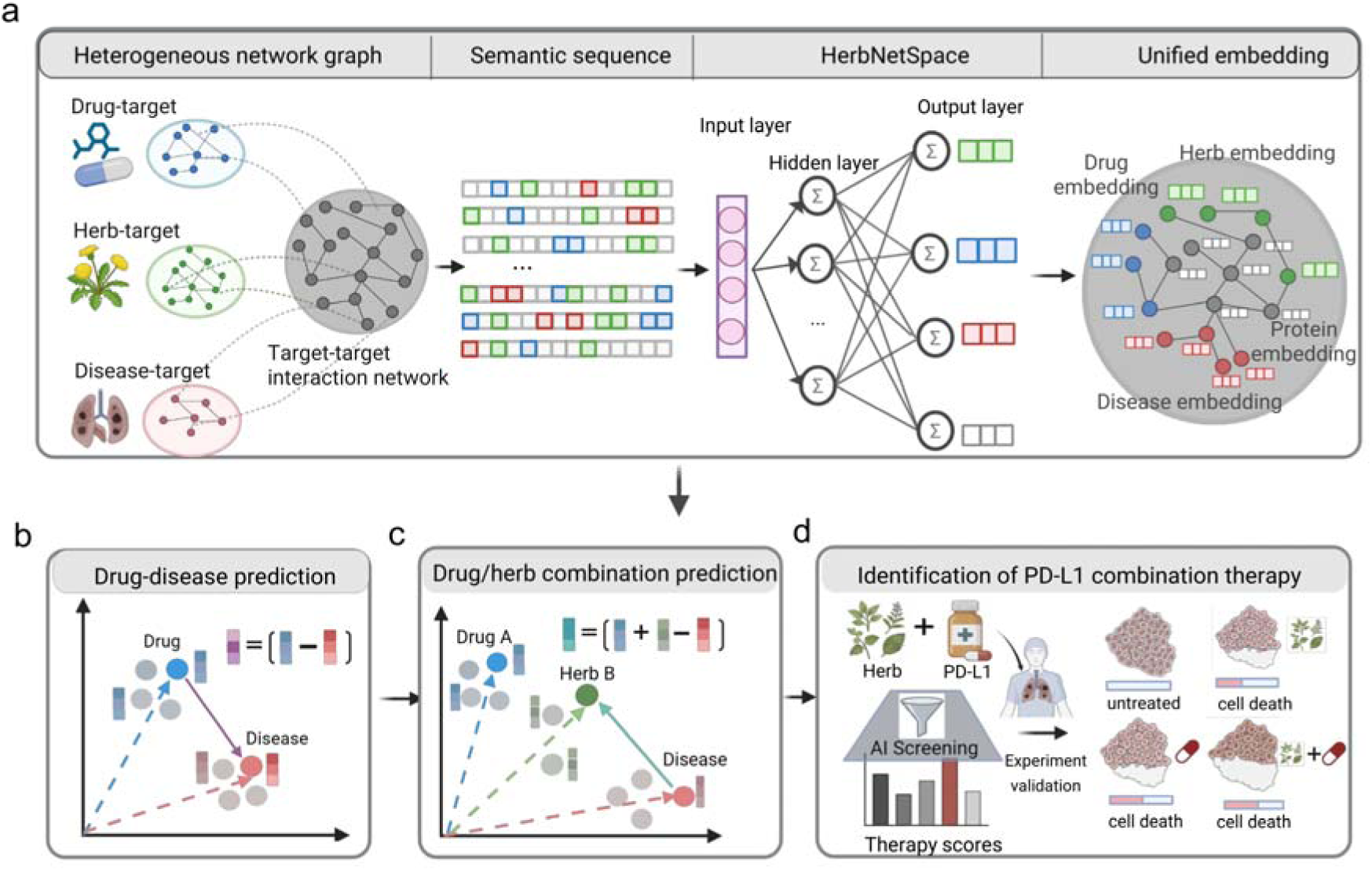
The Shema of the unified foundation model HerbNetSpace for PD-L1 combination therapy. **(a)** HerbNetSpace was developed to project herbal medicines, drugs, and diseases into unified high-dimensional embeddings, providing essential representations for subsequent tasks. Integrated multidimensional BiomedKG with its interaction was first constructed on which Semantic-guided random walks then can be performed to generate rich data sequences. **(b-c)** The unified embedding of drugs, herbs, and diseases enabled us to develop diversity downstream tasks, such as herb-disease associations and herb-drug combination prediction models. **(d)** Herb-drug combination prediction models can be applied to prioritize herbs for PD-L1 combination therapy, that potentially improve PD-L1 sensitivity in cancer treatment.

HerbNetSpace performs semantically guided random walks over this multilayer graph. During network traversal, the walk alternates between molecular interactions and semantic teleportation, allowing the model to capture both target-level connectivity and higher-order pharmacological similarity (**Fig. 1a**). The resulting node sequences are used to train a heterogeneous skip-gram model, generating embeddings that encode structural, functional and semantic relationships among herbs, drugs, diseases and genes. In this way, botanical medicine is represented as a pharmacological entity within the same coordinate system as single drugs and disease states, enabling downstream tasks such as herb-drug combination prediction (**Fig. 1b**), botanical disease repositioning (**Fig. 1c**), and interpretable path analysis.

### HerbNetSpace embeddings accurately encode therapeutic interactions between traditional and modern medicine theories

We then evaluate whether HerbNetSpace embeddings accurately encode therapeutic interactions between traditional and modern medicine theories (**Fig. 2a**). First, we employed t-SNE for dimensionality reduction and clustering. Clear separations between herbs, drugs, and diseases were observed (**Fig. 2b**), with herb nodes clustering closer to diseases than to drugs. This reflects stronger herb-disease associations, highlighting the therapeutic advantages of multi-component herbal systems. Among the random walk processes, the edge-type transition matrix M is generated using an iterative expectation-maximization (EM) algorithm based on the GBA principle. After many rounds of iteration, the final transition probability matrix revealed that herb-target interactions (0.27) were less likely to link target-target compared to drug-target (0.43) and disease-target (0.47) connections (**Fig. 2c**). This suggests that herbs are less likely to share common targets than drugs or diseases, consistent with their multi-target mechanisms.

**Fig. 2.**
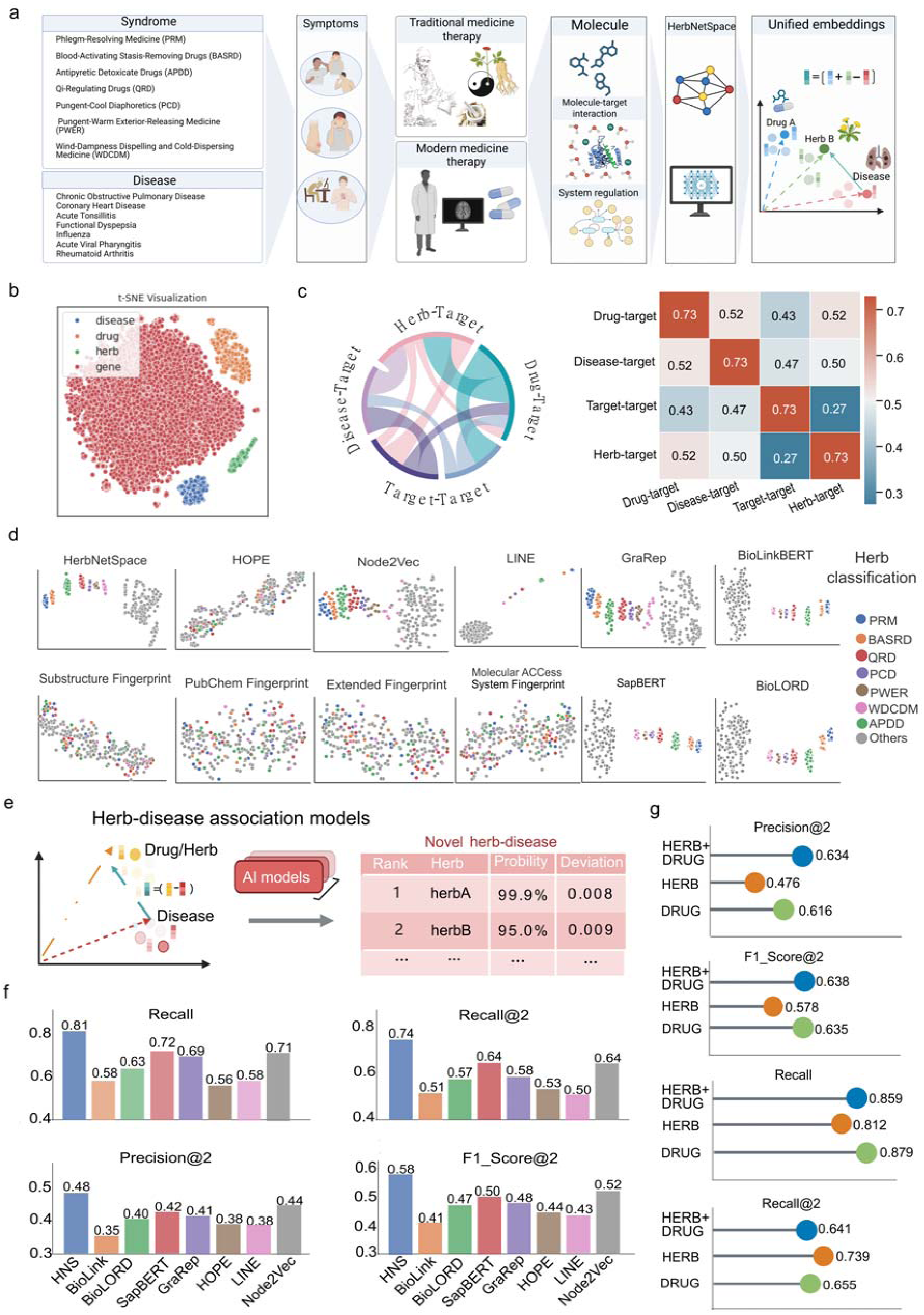
Representative ability of HerbNetSpace for pharmacological interactions between drug, herbal medicine and diseases. **(a)** HerbNetSpace bridges the gap between traditional medicine and modern medicine theories via the compound/ingredients among protein-protein interaction networks. Also, our framework can project the syndrome-to-disease mapping to unlock the potential of herbal medicines based on their indications in traditional medicine theory. **(b)** Unified embedding distribution of herbs, drugs, diseases, and genes in a shared space. **(c)** Heatmap for the transition probability matrix across different edge types in the BiomedKG. **(d)** t-SNE plot of the discriminative ability of HerbNetSpace embeddings for syndrome classification of herbal medicines against other baseline embedding methods. **(e)** Schema of herb-disease association prediction model. **(f)** Comparison of prediction ability of HerbNetSpace (HNS) embeddings against other graph embedding methods, including GraRep, HOPE, LINE, Node2vec, BioLORD, BioLink, and SapBERT, for herb-disease association prediction. **(g)** Performance comparison of herb-disease associations with different features: the Herb+Drug model (complete dataset with herb-disease and drug-disease associations, DRUG+HERB), Herb-only model (herb-disease associations only, HERB), and Drug-only-model (drug-disease associations only DRUG).

To evaluate alignment with traditional medicine, we analyzed seven herbal syndromes. These traditional syndromes can be considered a set of functionally related diseases in modern medicine. We selected seven with significant herb representation for further analysis: Phlegm-Resolving Medicine (PRM), Blood-Activating Stasis-Removing Drugs (BASRD), Antipyretic Detoxicate Drugs (APDD), Qi-Regulating Drugs (QRD), Pungent-Cool Diaphoretics (PCD), Pungent-Warm Exterior-Releasing Medicine (PWER), and Wind-Dampness Dispelling and Cold-Dispersing Medicine (WDCDM). We compared HerbNetSpace against molecular fingerprints (Extended, MACCS, Substructure, PubChem), graph embedding methods (GraRep, HOPE, LINE, Node2Vec), and biomedical pretrained language encoders (BiolinkBERT, BioLORD, SapBERT). Generally speaking, herbs within the same syndrome form cohesive clusters in the embedding space (**Fig. 2d**) except WDCDM and PCD. More importantly, HerbNetSpace, GraRep, Node2Vec, BiolinkBERT, BioLORD, and SapBERT achieved the clearest separations between syndromes (**Fig. 2d**), whereas molecular fingerprints-based features exhibited substantial overlaps. This underscores the superiority of learned network- and text-based embeddings over hand-crafted features in capturing the biological complexity of herbal medicines.

We then asked whether the HerbNetSpace representation accurately captured the association between herb and disease. We trained herb-disease prediction models using manually curated herb-disease pairs (**Fig. 2e**). Across different machine learning methods, XGBoost (XGB) achieved superior performance for herb-disease prediction using HerbNetSpace-derived features than random forest (RF), multilayer perception (MLP), and gradient boosting machine classifiers (GBM) (**Fig. S2a**). XGBoost model using HerbNetSpace embeddings achieving recall, recall@2, precision@2, and F1-score@2 values of 0.81, 0.74, 0.48, and 0.58 (**Fig. S2a-b**). Benchmarking against alternative embedding strategies showed that HerbNetSpace (HNS) outperformed molecular fingerprints, standard graph embeddings, and biomedical language model-derived features for herb-disease association prediction with the (**Fig. 2f**), respectively.

Notably, models trained on both drug and herb (DRUG+HERB) performed better than HERB models at recall, recall@2, precision@2, and F1-score@2 (**Fig. 2g**). While DRUG achieves similar performance with DRUG+HERB scenarios. This result supports the central premise that transferring pharmacological knowledge from drug datasets improves herb prediction.

These results demonstrate that HerbNetSpace embeddings capture the complex pharmacological associations and interactions between herbal medicines, drug and diseases via the protein and protein interaction network.

### Unified herb-drug-disease embeddings improve prediction of therapeutic combinations

Studies have shown that combining natural products from herbal medicines with approved drugs can reverse drug resistance and reduce toxicity. However, due to the lack of herb-drug combination records, it is challenging to develop combination models for drug and herbal medicines for a long time. Our unified embedding space captured interactions among the cellular activities of herbs, drugs, and diseases, which are critical to the underlying synergistic mechanisms of drug combinations ^50^. Therefore, our HerbNetSpace-derived representation allowed us to develop a general model trained on drug-drug combination datasets that can be transferred to for herb-herb and herb-drug combinations prediction.

We extracted 2,200 combinations and their Loewe additivity scores across 10 specific diseases (cell lines) from the DrugComb database ^51^. Drug combinations with Loewe scores greater than 10 were classified as synergistic (n=1,863), while those with scores less than 10 were classified as non-synergistic (n=337). Each combination was represented as the sum of the two drug embeddings, weighted by the disease- or cellular-context embedding, thereby encoding both partner identity and disease context (**Fig. 3a**).

**Fig. 3.**
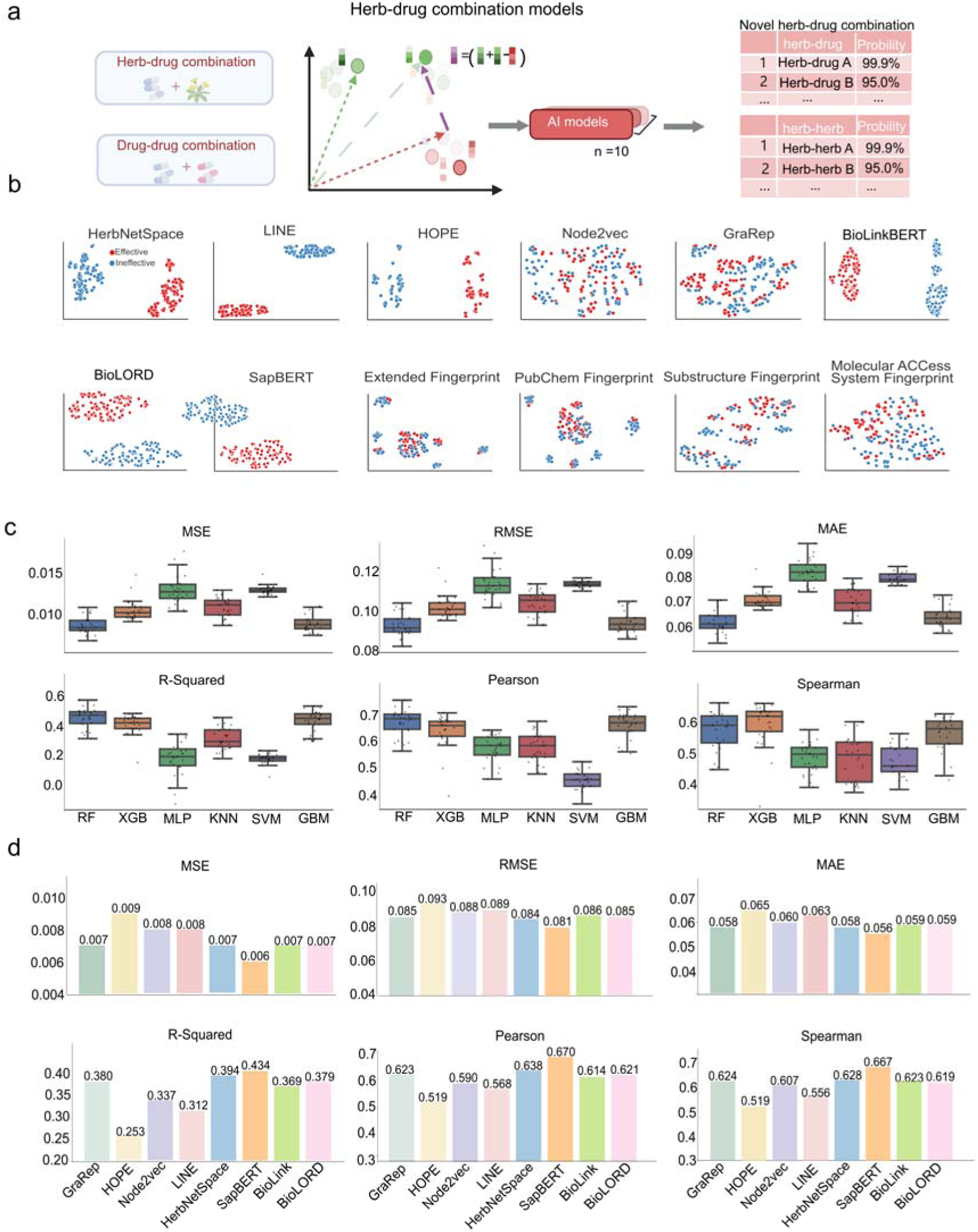
Drug combinations model performance using HerbNetSpace-derived representation. (**a)** Construction of drug combination models using various machine learning methods with HerbNetSpace-derived features (drug A + drug B – Disease C) to predict synergistic scores. (**b)** t-SNE plot for the discrimination ability of HerbNetSpace embeddings to distinguish synergistic versus antagonistic drug combinations compared with other embedding methods. (**c)** Comparison of drug combination model performance across machine learning methods. (**d)** Predictive performance of drug combination models from HerbNetSpace versus other embedding methods.

HerbNetSpace embeddings showed a stronger separation between synergistic and non-synergistic combinations than conventional molecular fingerprints (**Fig. 3b**), including Extended, MACCS, Substructure, and PubChem. The random-forest model using HerbNetSpace features achieved an RMSE of 0.0823, MAE of 0.0545, R-squared of 0.56, Pearson correlation of 0.76, and Spearman correlation of 0.66 (**Fig. 3c**). More importantly, it is noteworthy that HerbNetSpace achieved consistently competitive performance than advanced graph-embedding methods (GraRep, HOPE, LINE and Node2vec) and biomedical language-model-derived representations (BiolinkBERT^52^, BioLORD^53^ and SapBERT^54^) (**Fig. 3d**).

Random walking is critical for effective embedding learning. To optimize model performance, we tested 27 scenarios by varying teleport factors (τ = 0.30, 0.50, 0.70), walk lengths (W = 5, 10, 20), and path numbers (N = 50, 100, 500). HerbNetSpace embedding derived from T3N2W3 (τ = 0.7, W = 20, N = 100) shows the best performance (**Fig. S3**), suggesting that more profound and longer walks within the heterogeneous network improved prediction accuracy, capturing more informative interactions for combination prediction.

These results indicate that semantically guided embedding of herbs, drugs, and diseases provides combination-relevant information not captured by chemical structure alone.

### HerbNetSpace nominates *Cuscuta chinensis* as a botanical enhancer of atezolizumab therapy

Having established that HerbNetSpace representations support combination prediction, we applied the framework to identify herbs potentially combined with PD-L1 blockade. We focused on atezolizumab, an anti-PD-L1 antibody, and systematically scored all potential herb-atezolizumab pairs in the disease context of lung cancer (**Fig. 4a**).

**Fig. 4.**
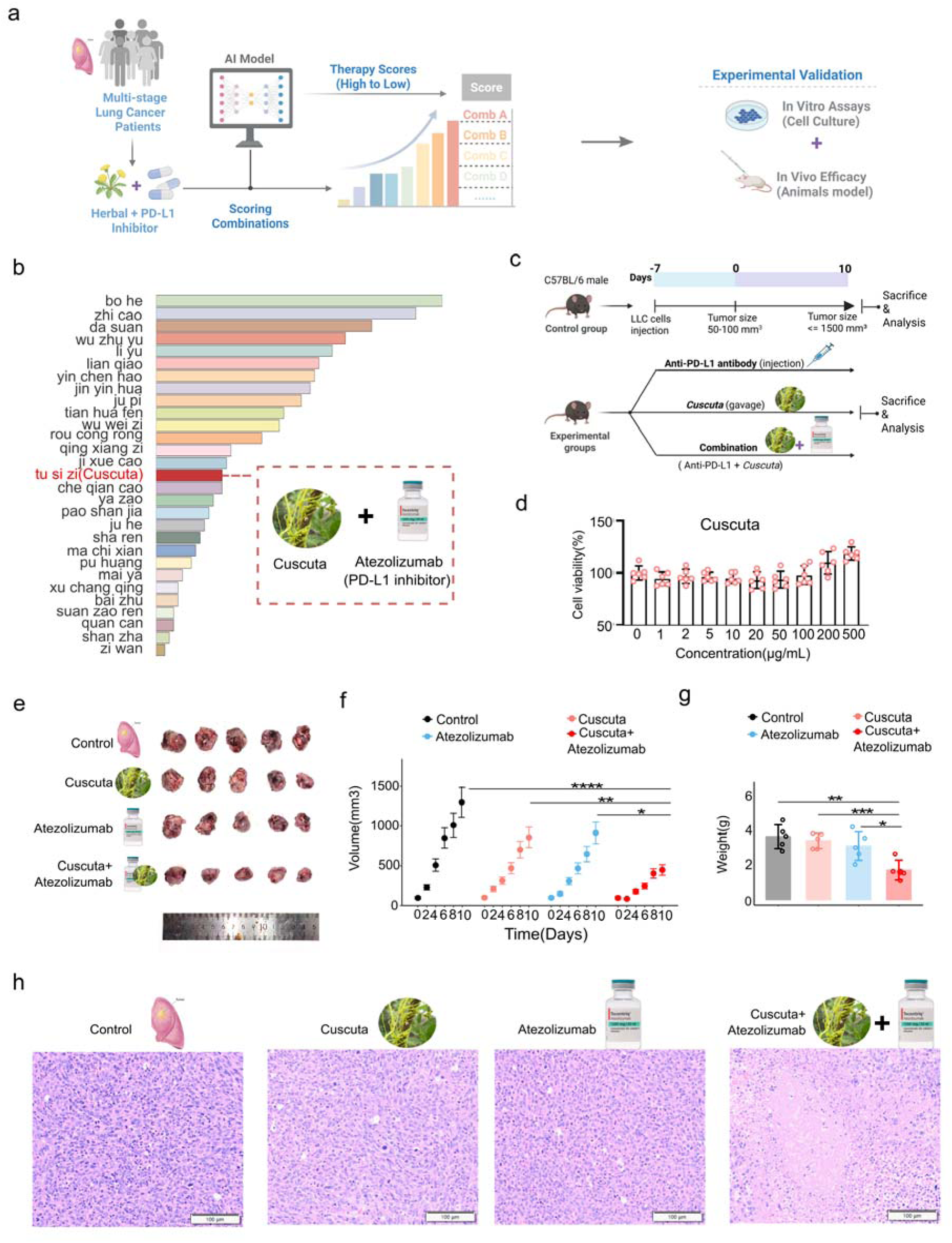
Identifying combinational therapy between Cuscuta and PD-L1 inhibitor Atezolizumab via drug combination modelling. **(a)** The workflow for potential therapeutic combinations in lung cancer using drug combination modelling, focusing on the PD-L1 inhibitor Atezolizumab. (**b)** Top 30 model-ranked combinations of herbal medicines with PD-L1 inhibitors (Atezolizumab) in lung cancer. (**c)** Schematic diagram showing treatment and behavioral assessment of four groups, including sham, Cuscuta, Atezolizumab, and Cuscuta + Atezolizumab. (**d)** Cytotoxicity assessment of Cuscuta extract in LLC cells. (**e)** Experimental validation of Cuscuta for improving the sensitivity of Atezolizumab in tumor images. (**f)** Tumor growth curves. (**g)** Tumor weights at the study endpoint. (**h)** Representative photomicrographs show H&E staining of tumor from sham, Cuscuta, Atezolizumab, and Cuscuta + Atezolizumab.

Among the top-ranked herb candidates, *Cuscuta chinensis Lam* (Cuscuta) emerged as a promising partner (**Fig. 4b**). Cuscuta has been reported to exhibit significant biological activities, including immunomodulation and anti-suitor effects ^55,56^. However, synergistic effects of Cuscuta with atezolizumab have not been reported as far as we know.

We evaluated the predicted combination in a Lewis lung carcinoma syngeneic mouse model using four groups: control, Cuscuta, atezolizumab and Cuscuta+atezolizumab (**Fig. 4c**). In *vitro* cytotoxicity assays, Cuscuta extract did not significantly reduce LLC cell viability at the tested concentrations. This result indicates us a relatively low possibility of direct tumor-cell killing effects in *vivo* (**Fig. 4d**). In animal model experiments, the combination group showed the strongest reduction in tumor volume and tumor weight compared with control and monotherapy groups (**Fig. 4e-g**). Histological evaluation further supported greater tumor regression in the combination group, with reduced cellular density and disrupted tumor-tissue architecture relative to untreated tumors (**Fig. 4h**).

These findings establish Cuscuta-Atezolizumab as the primary biological discovery of the study. Importantly, the experimental pattern supports a model in which Cuscuta enhances the immunomodulatory effect of PD-L1 blockade rather than acting as a direct cytotoxic agent. This observation motivated us to investigate the mechanisms underlying tumor microenvironment remodeling and immune-cell mobilization during combination treatment.

### Cuscuta improves the effects of PD-L1 blockades Atezolizumab by antigen-presentation-associated immune remodeling via Single-cell virtual perturbation analysis

To investigate the mechanism underlying the Cuscuta-Atezolizumab synergy, we developed a single-cell virtual perturbation analysis that integrates Cuscuta-induced transcriptional changes with single-cell characterization of lung cancer. We analyzed single-cell RNA-seq data from GSE131907, comprising lung cancer and healthy control samples. Additionally, Cuscuta perturbation signature on H1650 cells was also compiled by bulk RNA data (**Fig. 5a**).

**Fig. 5.**
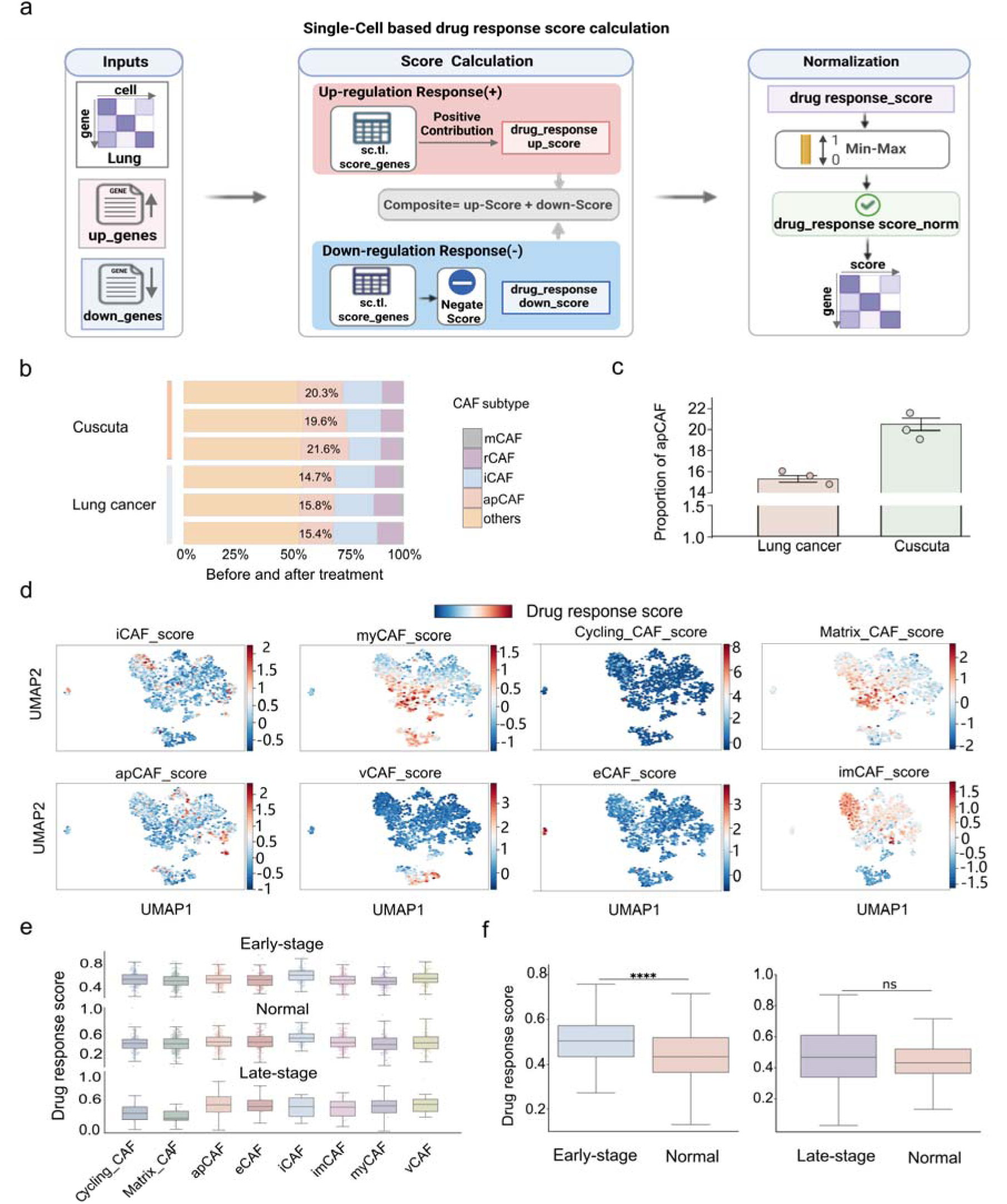
AI-driven virtual cell models to understand the synergistic mechanism of Cuscuta and PD-L1 blockade at cellular and molecular interactions. **(a)** The schematic workflow for understanding the mechanism of action underlying Cuscuta’s synergy with PD-L1 blockade across various immune cells and CAFs. We integrated transcriptional perturbation data from Cuscuta treatment with single-cell characterization of lung cancer across diverse CAF types. (b) CAF subtype proportions change before and after Cuscuta treatment inferred by EPIC deconvolution; values on the right indicate the apCAF fraction. **(c)** Proportion of apCAF in control versus Cuscuta-group. **(d)** Single-cell cell type annotation in early-stage lung cancer patients. **(e)** CAF subtype Enrichment scores of Cuscuta in early-stage lung cancer, normal lung, and late-stage lung cancer single-cell datasets based on DEGs from the Cuscuta-treated groups. **(f)** The apCAF drug-response scores of Cuscuta on different lung cancer from early-stage and late-stage versus normal lung tissue.

Then, we tried to infer the cellular contexts that most likely to respond to Cuscuta-associated transcriptional modulation. To achieve this goal, the perturbation signature of Cuscuta was projected across single cells from different lung cancer cell population via pathway enrichment approach. The analysis highlighted antigen-presentation-associated cancer-associated fibroblast (apCAF) states as a potential mediator of synergy (**Fig. 5b-c**). Cuscuta-associated enrichment score was elevated in early-stage lung cancer compared with normal samples, with a more modest signal in late-stage disease (**Fig. 5d-f, Fig. S4a–e**), suggesting that the Cuscuta may act within a stage-dependent therapeutic window. These results suggest that Cuscuta may act within a stage-dependent therapeutic window and amplify antigen-presentation-associated stromal programs to improve response to PD-L1 blockade.

We next validate the synergistic mechanism by observing the changes of immune regulating factors on animal models. Flow cytometry showed that combination treatment increased tumor infiltration by CD11b^+^ cells, a compartment that contains antigen-presenting and innate immune populations (**Fig. 6a-d**). The combination also significantly increased tumor-infiltrating CD3^+^CD8^+^T cells compared with control and anti-PD-L1 monotherapy groups, indicating enhanced recruitment or maintenance of cytotoxic T-cell immunity (**Fig. 6a-d**). In the spleen, Cuscuta-containing regimens expanded the systemic CD8^+^ T-cell reservoir, supporting a model in which Cuscuta potentiates PD-L1 blockade by reshaping both local and systemic immune states (**Fig. 6e-f**).

**Fig. 6.**
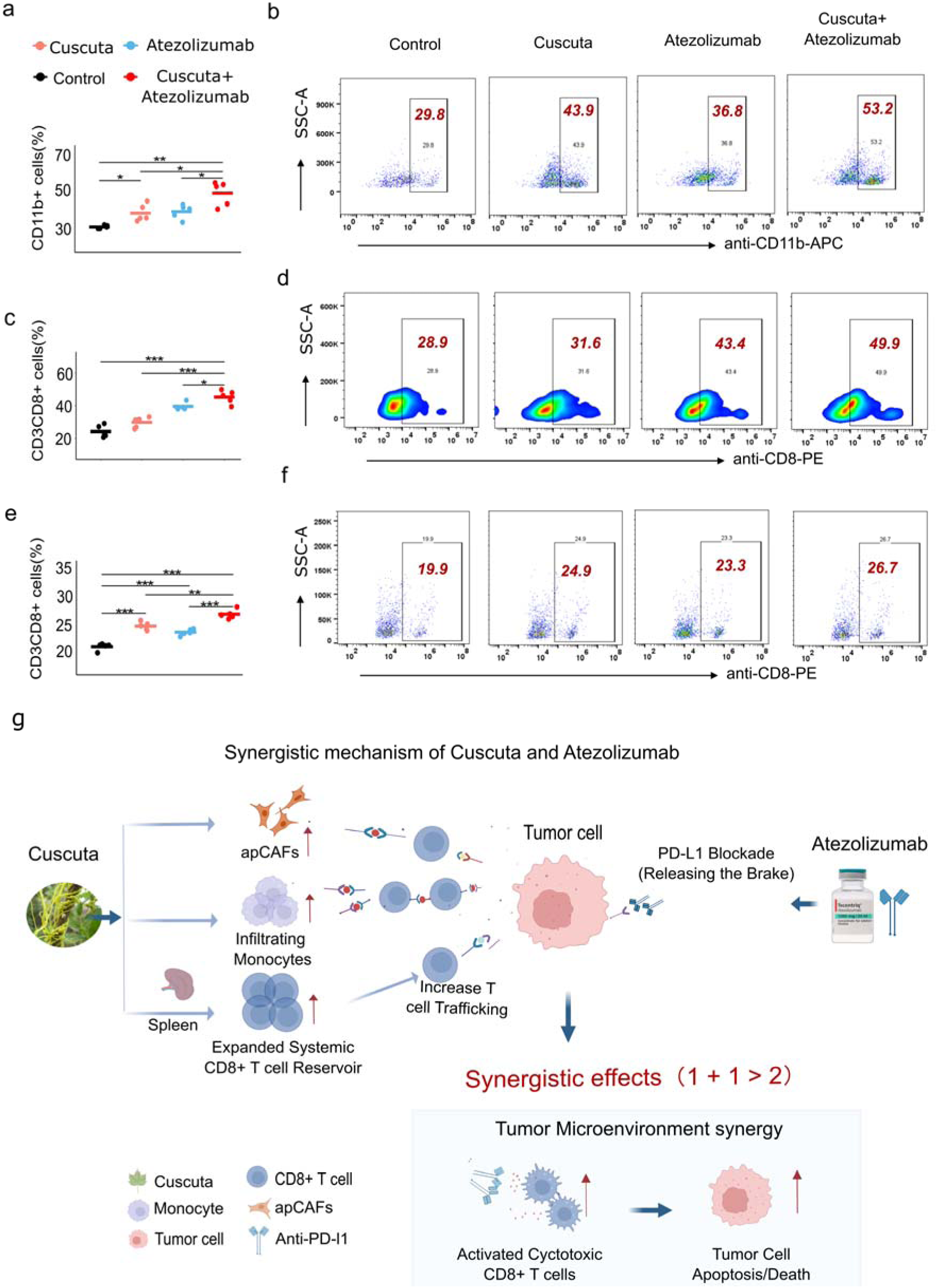
Mechanism of action underlying Cuscuta’s synergy with PD-L1 blockade from the immune cell context. (a-b) Flow cytometric analysis of CD11b^+^ cells in the tumor microenvironment. **(c-d)** Flow cytometric analysis of CD3^+^CD8^+^ cells in the tumor microenvironment. **(e-f)** Flow cytometric analysis of CD3^+^CD8^+^ cells in the spleen. **(g)** The hypnosis on the synergistic mechanism of Cuscuta in combination with PD-L1.

Together, the computational and experimental data suggest that Cuscuta may improve the effects of Atezolizumab by enhancing an immune-remodeling program, involving antigen-presentation-associated stromal states, innate immune infiltration and CD8+ T-cell immunity (**Fig. 6g**).

### Retrospective real-world validation of Cuscuta-Atezolizumab combination for lung cancer

To confirm the synergistic effects of Cuscuta for PD-L1 blockade, we performed a retrospective electronic medical record analysis. We first attempted this in non-small-cell lung cancer (NSCLC) at Nanjing Hospital of Chinese Medicine. Finally, 12 NSCLC patients were -treated with PD-1/PD-L1. To study whether Cuscuta improves the effects of PD-1/PD-L1 for other cancers, we also performed an exploratory retrospective analysis of electronic medical records from patients with colorectal neoplasms who received PD-1/PD-L1-axis blockade. The source database contained 17,318 patients with colorectal neoplasms and 235,547 longitudinal clinical encounters. Among these, 85 patients had documented exposure to PD-1/PD-L1 inhibitors (**Fig. 7a**). Among these, 85 patients with colorectal neoplasms had documented exposure to PD-1/PD-L1 inhibitors.

**Fig. 7.**
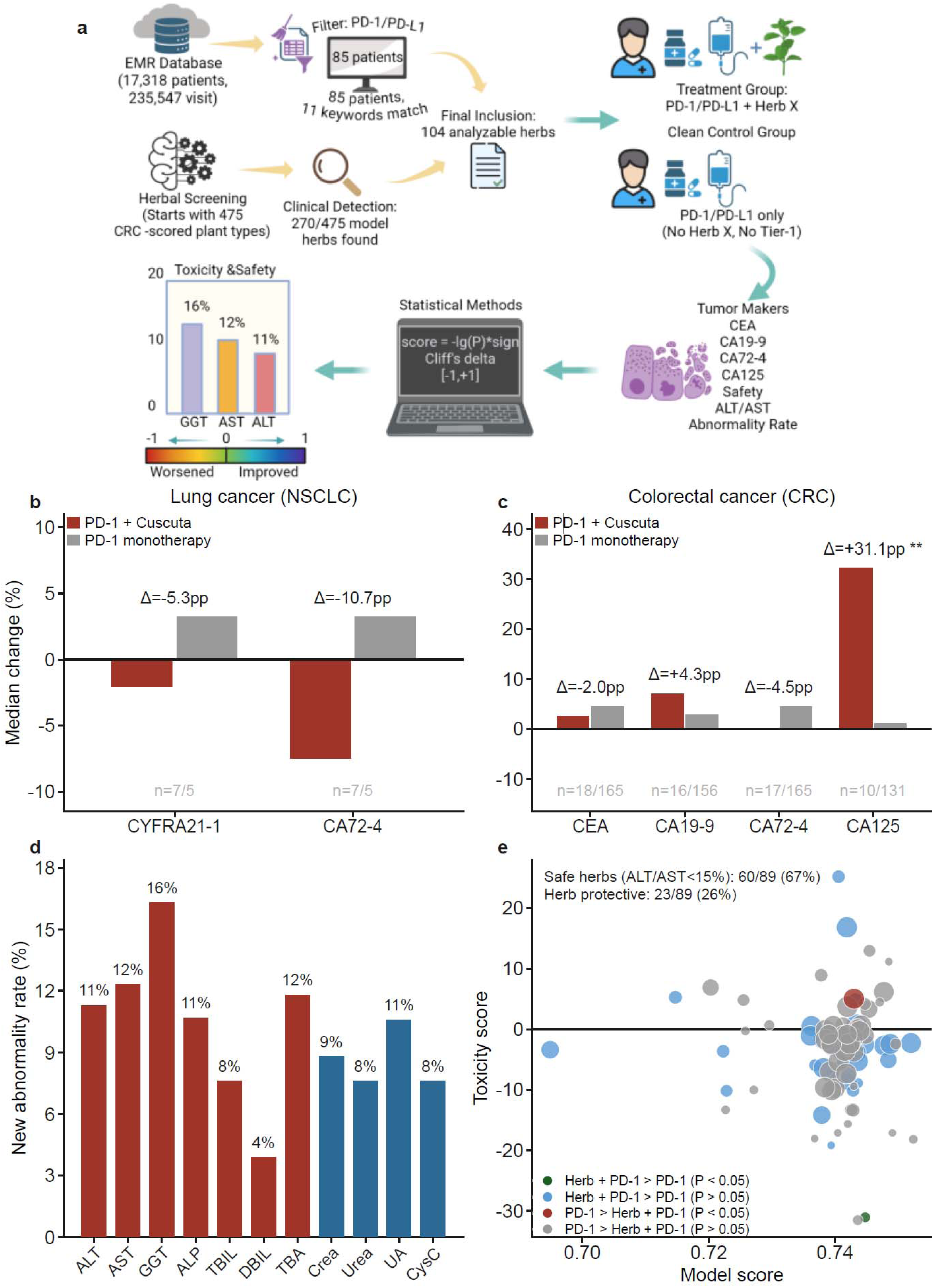
Retrospective real-world validation supports improvement for the clinical effects when Cuscuta combined with PD-L1 blockade than PD-L1 monotherapy. **(a)** Schematic of the retrospective real-world validation workflow. Electronic medical records of patients with colorectal can lung cancer were screened to identify users of PD-1/PD-L1-axis blockade. An iterative clean-control design was used to reduce contamination from recurrently co-prescribed high-signal herbs. (b) Cuscuta-containing lung cancer (NSCLC) patients showed favourable changes in CYFRA21-1and CA72-4 relative to clean controls. (c) Cuscuta-containing colorectal cancer patients (CRC) showed worsening of CA125 relative to clean controls, whereas CEA, CA19-9 and CA72-4 were comparable. (d) Baseline laboratory abnormality rates among PD-1/PD-L1-treated control records across hepatic and renal indices. (e) Relationship between HerbNetSpace model scores and the overall toxicity score across 89 herbs. Model scores were independent of laboratory toxicity; 60 of 89 herbs (67%) met the ALT/AST < 15% safety threshold and 23 (26%) showed an overall toxicity-reducing profile.

Because botanical co-medication was nearly universal in this cohort and patients typically received multi-herb prescriptions, the dataset did not contain a clinically meaningful PD-1/PD-L1 monotherapy control group. We therefore designed a clean-control strategy to evaluate whether model-ranked herbs were associated with differential biomarker responses while minimizing contamination from other strongly associated herbs. In detail, for each anchor herb, PD-1/PD-L1-treated encounters containing that herb were compared with PD-1/PD-L1-treated encounters without the anchor herb and additionally depleted of a high-confidence co-prescribed herb set (**Fig. 7a**). For each herb–marker pair, we calculated the difference in median relative biomarker change between the herb-exposed and clean-control groups and converted the Mann–Whitney U-test result into a signed evidence score, with positive values indicating greater marker reduction in the herb-exposed group.

We next examined whether the clinical records captured cancer-context specificity predicted by the model. Four routinely measured tumour markers were examined: CEA, CA19-9, CA72-4 and CA125. For each anchor herb and each marker, we calculated the difference in median relative change between the herb-exposed and clean-control groups and converted the corresponding Mann–Whitney U-test result into a signed evidence score, with positive values indicating greater marker reduction in the herb-exposed group. Cuscuta chinensis was prioritized by HerbNetSpace as a botanical partner for PD-L1 blockade in lung cancer at 32nd, but not in colorectal cancer with the rank at 289th. Interestingly, this prediction can be validated with real-world clinical observation. To be specific, Cuscuta-containing lung cancer (NSCLC) patients showed favorable changes in CYFRA21-1and CA72-4 relative to clean controls while Cuscuta-containing colorectal cancer patients showed worsening of CA125 relative to clean controls (**Fig. 7b**), whereas CEA, CA19-9 and CA72-4 were comparable (**Fig. 7c**). Retrospective real-world analysis suggested that our herb-drug combination prediction model is capable to prioritize herbs which have potential to be combined with PD-L1 blockade.

Clinical safety was further evaluated by monitoring new-onset abnormalities in hepatic, renal, and nutritional laboratory parameters following herbal exposure. In the context of drug-induced liver injury (DILI), elevations in alanine aminotransferase (ALT) and/or aspartate aminotransferase (AST) are the conventional laboratory anchors for drug-induced liver injury, herbs whose new-onset ALT or AST abnormality rate remained below 15% were considered to meet the predefined laboratory-safety threshold. Among the 89 herbs with paired efficacy and toxicity data, 23 (26%) showed an overall toxicity-reducing profile, and 60 (67%) met this safety threshold (**Fig. 7d–e**). For reference, PD-1 inhibitor monotherapy was associated with mean new-onset abnormality rates of approximately 10% for ALT and 13% for AST; concomitant use of TCM did not systematically increase toxicity above this baseline.

## Discussion

A combination of Anti-PD1 therapy and herbal medicines has provided ideal cancer treatment, as herbal medicines could not only promote our overall immune system condition to anti-tumor but also improve the sensitivity of patients to Anti-PD1 therapy. However, current combination prediction models are predominantly designed for single drugs, limiting their applicability to the complexity of herbal medicines. In this study, we developed a semantic information-guided framework, HerbNetSpace, to map herbal medicines and single drugs into a unified graph embedding that can decipher their pharmacological characteristics. This pharmacological embedding was universal across various downstream tasks, enabling integrated analysis of herbal medicines and drugs, including drug repurposing and herb-drug combinations. Across combination prediction and herb-disease association prediction tasks, HerbNetSpace-derived embeddings outperformed chemical fingerprints, standard graph embeddings and biomedical language-model-derived representations, supporting the value of knowledge-guided multimodal graph representation for complex pharmacological systems.

The major biological discovery of this work is the identification of Cuscuta chinensis as a botanical enhancer of PD-L1 blockade. The combination of Cuscuta and PD-L1 reduced tumor growth more effectively than monotherapy in a syngeneic lung cancer model, whereas Cuscuta exhibited minimal direct cytotoxicity against LLC cells. This pattern suggests an immune-mediated mechanism rather than a simple additive tumor-cell-killing effect. Single-cell virtual perturbation analysis linked Cuscuta-associated transcriptional programs to antigen-presentation-associated stromal states, and immune profiling confirmed enhanced infiltration of CD11b^+^ cells and CD8^+^ T cells under combination therapy. These findings provide a mechanistic rationale for combining botanical immune modulators with checkpoint blockade ^8,9,22–24,26^.

As far as we know, this is the first model to focus on the combination of PD-1/PD-L1 antibodies and herbal medicines, learning them as a unified representation. Technically, a major advantage of our study is the integration of herbal medicines and single drugs into a unified network space. The vast repository of known drug-disease associations for single drugs not only facilitates drug repurposing but also enhances the exploration of natural products. Given the multi-component, multi-target, and multi-pathway nature of herbal medicines, a systematic approach is essential for their effective repositioning^57^. However, most existing GNN models for herbal medicine repurposing fail to incorporate prior knowledge of drug-disease associations^58^. While several frameworks, such as intelligent dialectical models^48,49^, FordNet^59^, TCM-HPs^60^, APN^61^, HGNA-HTI^62^, MGAT^63^, and KGRN, have been proposed, they often treat herbs and their targets as separate embeddings learned through distinct networks. In contrast, our framework utilizes a unified embedding derived from an integrated BiomedKG, enabling a more comprehensive capture of the complex interactions between biological entities. Notably, the drug repurposing and drug combination models from our work outperformed classic knowledge graph embedding models and even the latest major biomedical language models, such as TransE, DistMult, and ComplEx. This result suggests that our framework, based on a random walk on the protein-protein network, is superior to existing models for multiple-level heterogeneous networks in complex systems such as herbal medicines. Additionally, in this study, our unified embeddings of herbs, drugs, and diseases mainly target drug repurposing for specific diseases. Therefore, known herb-disease and drug-disease associations are not involved in the integrated BiomedKG to avoid data leakage. This unified embedding could serve as a language token embedding for a wide range of downstream tasks.

Several limitations remain. First, experimentally validated herb-disease and herb-drug combination datasets are still small, and many herb-target links rely on prediction or database aggregation. Larger curated datasets and prospective validation will be needed to improve robustness. Second, the active constituents responsible for the synergy of Cuscuta and anti-PD-L1 and the anti-fibrotic effect of Litchi seed extract remain incompletely defined. Third, the apCAF-related mechanism inferred from single-cell virtual perturbation analysis should be considered hypothesis-generating until validated by spatial, lineage, or perturbation experiments in tumor tissues. Fourth, additional safety, pharmacokinetic, and interaction studies are required before clinical translation of botanical-checkpoint combinations. Despite these limitations, HerbNetSpace provides a scalable framework for rational botanical-drug discovery and offers a route to integrate herbal medicines into modern precision combination therapy.

In summary, we developed HerbNetSpace, a knowledge network-based biomedical language model that could accurately prioritize potential herbs and PD-L1 combination. This novel framework would provide insights into the clinical combination therapy of herbal medicines as an alternative to PDL1 antibodies.

## Method

### Construction of the integrated herb-drug-disease biomedical knowledge graph

Describe ETCM, TCMSP, TCMID, MSI, HetioNet, KEGG, DrugBank, disease ontologies, herb co-prescription data, UMLS/UniProt/InChIKey standardization, and the final graph scale.We constructed a robust biomedical knowledge graph to facilitate drug repurposing and combination therapy research involving herbal medicines and single drugs, integrating diverse data sources and applying advanced computational techniques.

#### Herb-Ingredient pairs

We collected relevant herbs and their ingredients from three databases for herbal medicines: the Encyclopedia of Traditional Chinese Medicine (ETCM)^64^, the Traditional Chinese Medicine Systems Pharmacology (TCMSP)^65^, and the Traditional Chinese Medicine Integrated Database (TCMID)^66^. We then utilized the admetSAR database to calculate the oral bioavailability and drug-likeness of these components, filtering out those with poor oral bioavailability (<0.30) and drug-likeness (<0.70)^67^.

#### Multi-scale interactome (MSI) network

The MSI^41^ network is a multi-scale, heterogeneous BiomedKG that encompasses both molecular-scale interactions and functional annotations, providing 8,586 drug-target, 25,212 disease-target, and 5,926 drug-disease interactions.

#### HetioNet

HetioNet^40^ is a comprehensive BiomedKG that integrates diverse biomedical data, enabling exploration of complex relationships among diseases, drugs, genes, and other biomedical entities. It includes 137 diseases, 1,552 drugs, and 20,945 genes, with the network comprising 755 drug-disease, 51,429 drug-gene, 27,977 disease-gene, and 474,526 gene-gene interactions.

#### KEGG

KEGG is a database and online analysis tool used primarily to understand gene and gene product functions and to study biological systems. It provides 2,272 drug diseases, 6,319 disease-targets, and 11,860 drug-target associations.

#### Drug and disease ontologies

We utilized the ATC classification hierarchy to structure drug hierarchies across all three BiomedKGs. ATC codes were assigned to drugs using information from DrugBank^68^. HetioNet’s disease entities were mapped to the Disease Ontology 38 hierarchy. MSI diseases were mapped to the Medical Subject Headings (MeSH) ^69^ term hierarchy, and KEGG diseases were mapped to the ICD-10 ^70^ hierarchy. These hierarchies are structured as directed acyclic graphs of terms.

#### Herb ontologies

Unlike drug and disease ontologies, herb ontologies were generated based on their combinations in prescriptions. We assumed that higher co-occurrence indicates functional similarity. Herb ontologies were collected from TCMID^66^, including ancient texts, the Chinese Pharmacopeia, and other literature.

To handle heterogeneity across databases, diseases were standardized using the UMLS database, and all targets were standardized via the UniProt API (https://www.uniprot.org/help/api). Moreover, herb names were standardized to Pinyin, and ingredients and drugs from different databases were standardized using their InChIKey identifiers.

### Definition of herb-target associations

To perform a random walk on the BiomedKGs, the targets of herbal medicines are also necessary. However, herbal medicines are complex mixtures with multiple ingredients, and many of their targets remain unknown. Therefore, we redefined the targets of herbal medicines.

Firstly, we employed the wSDTNBI method ^71^ to predict the targets of herbal ingredients by analyzing structural similarities between herbal ingredients and known drugs. We selected the top 30 predicted targets for each herbal ingredient for further analysis. For herb-target associations, we treat herbs as complex systems with multiple ingredients that can exhibit synergistic effects through interactions within the protein-protein interaction (PPI) network. Therefore, we integrated the targets of each herbal ingredient to form a comprehensive set of herbal targets. In total, we collected 108,575 herb-target interactions. We define herb *h* as a set of ingredients (i_1_,i_2_,…,i_n_) where T_1_,T_2_,…,T_n_ represent the sets of targets for each ingredient *i*. Therefore, the targets for herb *h* can be defined as:

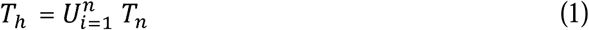

### Semantic similarity networks for herbs, drugs and diseases

To improve the prediction of drug- and herb-disease associations from a multi-layer GBA perspective, we integrated BiomedKG, which encompasses drug-gene-disease and herb-gene-disease relationships.

#### Hierarchical similarity measures

We used tree-structured annotations of drugs and diseases to assess semantic similarity. The hierarchical similarity between drug-disease pairs in MSI was calculated using the collected drug and disease ontologies.

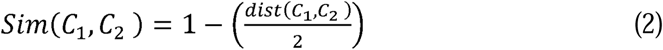

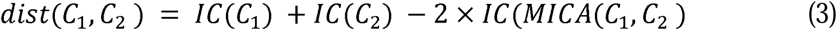

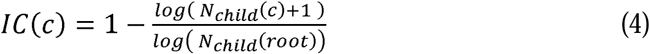

The distance between two terms *C_1_* and C_2_ in the hierarchy tree is measured by dist (*C_1_*,*C_2_*), which quantifies their dissimilarity based on their Information Content (IC). IC evaluates the informativeness of entity c by considering its frequency of occurrence in a biomedical corpus. Entities that occur more frequently are considered less informative and are assigned a lower IC value. *IC(c_1_)* and *IC(c_2_)* represent the *IC* values of two entities *C_1_* and *C_2_*, respectively. *N_child_(c)* denotes the number of children (subordinate terms) of the entity *c* within the hierarchy structure.

#### Herb node similarity

We collected clinical prescriptions for these herbal medicines used in traditional medicine from the TCMID database. We assumed that the more frequently two herbs appear together in prescriptions, the more semantically similar they are. To calculate the similarity between herb pairs, we applied a Laplacian transformation, defined as follows:

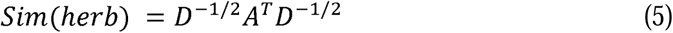

Where *D* is the degree matrix of two herbs, and *A* is the occurrence matrix between herb pairs.

#### Constructing similarity matrices

We constructed three similarity matrices S ∈ R^n∗n^ where n is the number of drugs, diseases, or herbs in a BiomedKG. To reduce noise and improve computational efficiency, we used a cutoff value of 0.4, as recommended by prior research.

### Semantic-guided random walk and HerbNetSpace embedding learning

To incorporate semantic-level information into the molecular-level BiomedKG, we enhanced the random walk algorithm with a teleportation operation guided by semantic information. In detail, the random walk generates a sequence of nodes, p = (*n_1_, n_2_, …, n_l_*), which is used in heterogeneous Skip-gram-based graph learning. For a network *G = (V,E)* with a node set *V* and edge set *E*, a node sequence of length *l* can be generated as follows:

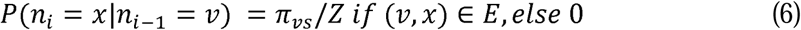

Let *n_i_ = x* and *n_i_ = v* represent the current node v and the next node x. The probability *P(n_i_ = x | n_i-1_ = v)* is the likelihood of selecting the next node *x* after the current node *v*. If *x* and *v* are connected by an edge *(v, x)* in graph *G*, the unnormalized transition probability *π_vs_* between nodes *v* and *x* is calculated, with *Z* as the normalizing constant.

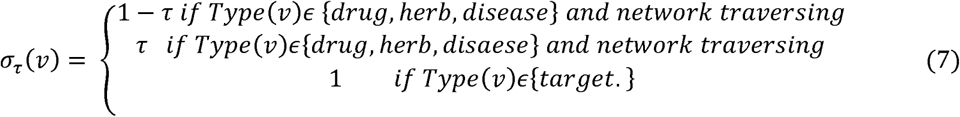

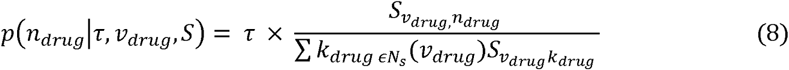

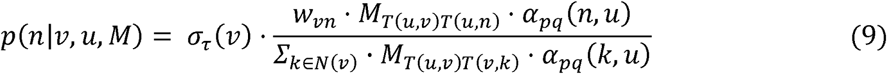

The choice between network traversal or teleportation for any node is determined by *σ_τ_(v)*. The transition probability between nodes is influenced by two key scenarios: teleportation *p*(*n_drug_*|*τ*,*v_drug_*,*S*) and network traversal *p(n | v,µ,M)*

#### Teleport operation

If the current node is a drug (*v□*), the probability *P(n* □*|v□, S)* represents the likelihood of selecting node *n□* after node *v□*, where *S* is the similarity matrix, and *N□ (v□)* is the neighboring node set of *v□* in the similarity matrix. *S(v□, n□)* is the similarity value between nodes *v* □ and *n□*.

#### Network traversal

Node sequences are generated from interaction graphs. The probability *P (n|v, u, M)* represents the likelihood of selecting node *n* after the current node *v* and the previous node *u*. Here, *w□□* is the edge weight between nodes *v* and *n*, and *pq* represents the search bias, incorporating parameters *p* (return parameter) and *q* (in-out parameter). The edge-type transition matrix M is used to determine transition probabilities between edge types and is updated iteratively via the Expectation-Maximization (EM) algorithm, based on the GBA principle.

We experimented with different path lengths (l = 5, 10, and 15) for each starting node. Additionally, we generated walk sequences of different lengths for each starting node (50, 100, and 150). Through this process, we identified the optimal embedding model.

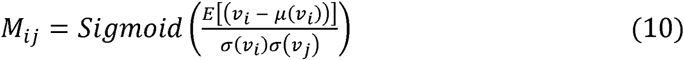

#### Node embedding generation for herb, drug, disease, and gene

For random walk processes, the edge-type transition matrix M is generated iteratively using an EM algorithm based on the GBA principle. For example, if *u*, v, n represent a target, drug, and herb, respectively, then *M_T(u,v)T(v,n)_* describes the transition probability from a drug-target edge to a drug-herb edge. The walk paths are initially empty, and the transition matrix M is initialized with all values set to 1. The iteration process follows these steps:

#### Maximization Step

A biased random walk is performed using the current transition matrix to generate a set of walk paths (denoted as l).

#### Expectation Step

The walk paths are used to update the transition matrix, accounting for correlations among edge types. The updates are guided by the sigmoid of Pearson’s correlation coefficient, calculated from the vectors of the edge types. These vectors are generated by tallying the occurrence of each edge type in the generated walk paths.

The random walk sequences, enriched with semantic information, are then fed into a heterogeneous Skip-gram model^45^ to learn local and global structural representations of the graph’s nodes. This process creates an embedding space for each node, capturing semantic and biological hierarchical features as modeled by DREAMwalk. These embeddings are later used for downstream analysis. As we aimed at downstream tasks, such as herb-disease associations, herb-disease and drug-disease associations were excluded during the random walk process to avoid data leakage.

The Skip-gram model’s representation learning optimizes an objective function that preserves neighborhood relationships. This optimization is performed using stochastic gradient descent with negative sampling. Importantly, negative sampling is performed only on nodes of the same type. A key parameter in this process is the window length, which defines the maximum distance between the current and predicted nodes in a sequence. In all models, we set the window length to four and the output vector dimension to 200.

### Combination prediction benchmark

We compared HerbNetSpace embeddings against ten types of features, including four molecular fingerprints (Extended, MACCS, Substructure, and PubChem) by RDkit Python packages^72^, four graph embedding methods (GraRep^73^, HOPE^74^, LINE^74^, Node2vec^75^), and three biomedical pretrained language encoders (BiolinkBERT, BioLORD, SapBERT). Unlike the HerbNetSpace framework, these baseline representations are not learned from the integrated herb–drug–disease network. Molecular fingerprints encode only chemical structure; graph-embedding methods are derived from graph-structured drug–target, target–target, and disease–target networks; and biomedical pretrained language encoders are trained on large-scale biomedical text corpora.

We first gathered drug-drug combination synergy scores from drug combination databases. This dataset includes synergy measurements from pairwise combinations of 206 drugs across 38 human cancer cell lines, spanning seven tissue types. The drugs include 26 experimental and 180 approved drugs. In this study, we use Loewe additivity values ^76^. The average synergy scores across multiple replicates were used to create a dataset of 2,200 drug-pair-cell-line combinations. Only combinations involving drugs present in our embedding library were included. The cell lines were mapped to their corresponding diseases using the Cellosaurus API ^77^.

Embedding for one pair of combinations was computed by performing element-wise addition of the embedding vectors of two drugs (drug-drug combinations), followed by element-wise subtraction from the disease embeddings. As in the drug/herb-disease prediction process, different machine learning methods were tested using randomly generated negative samples. These methods included RF, Extreme XGB, MLP, KNN, SVM, and GBM. The synergy scores were evaluated using MSE, RMSE, MAE, R-squared, Pearson’s r, and Spearman’s ρ.

### PD-L1 combination screening

Lung cancer remains the leading cause of cancer-related mortality. Although PD-1/PD-L1 blockade has improved outcomes in a subset of patients, its efficacy remains limited and is strongly influenced by the tumor microenvironment. Focusing on the PD-L1 inhibitor atezolizumab, we applied our drug-combination model to systematically evaluate all herb–atezolizumab pairs in lung cancer with a possibility score. Higher score indicates high possibility to create synergistic effects. Consequently, potential herbal medicine that may improve the drug sensitivity of atezolizumab could be prioritized.

### LLC syngeneic mouse model and anti-PD-L1 combination validation

#### Cuscuta Extract Cytotoxicity Analysis

The cytotoxicity of Cuscuta extract on LLC cells was assessed by a CCK-8 assay (Beyotime Biotechnology, Shanghai, China). For the experiment, cells were seeded into 96-well plates at approximately 5000 cells per well and incubated overnight. Then, the cells were incubated with 100 μL of fresh medium (10% FBS) containing varying concentrations of Cuscuta extract for 48 h. Subsequently, 5 μL of CCK-8 solution was added to each well, and the wells were incubated for an additional 4 h. After incubation, the absorbance of the medium was measured at 450 nm using a microplate reader (Tecan Infinite M1000 PRO) to calculate cell viability. All of the experiments were conducted three times to ensure reproducibility of the results.

#### *In vivo* efficacy studies

LLC cells (0.5 × 10^6^) in PBS were injected subcutaneously in the flank region of 6- to 8-week-old C57BL/6 male mice (SPF Biotechnology Co. Ltd. (Beijing, China)). When the tumor volume reached a predefined size (∼50-100 mm3), the animals were randomized into four treatment groups (five per group). Any mice found not in the tumor volume range (50 to 100 mm^3^) on the randomization day were excluded from the study. Anti-PD-L1 antibody (clone 10F.9G2, Bio X Cell) was administered via tail vein at a dose of 5 mg/kg on days 0, 3, and 6. Cuscuta extract (4 g/kg) and PBS were administered daily by oral gavage. The tumor size was monitored every 2 days. The tumor volume was calculated using the equation below:

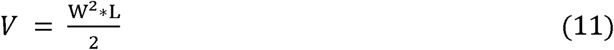

where V, W, and L are the tumor volume and the shortest and the longest diameter, respectively, as measured using a vernier caliper. The tumor measurement was performed blindly, i.e., the researcher performing the measurement was unaware of the group and focused on the details. Animals were euthanized once the tumors in the control group reached approximately 1500 mm³ or once the animals showed signs of any distress. The tumor tissue, liver, kidney, and lung were harvested for further immune and tissue characterization. All study protocols were approved by the Animal Ethics Committee of the School of Pharmacy, Hainan University (HPIACUC2025114).

### Single-cell virtual perturbation analysis

#### Acquisition of drug perturbation signatures

The transcriptional response profile of the H1650 cell line to *Cuscuta* treatment was retrieved from a previously published dataset^55^. We obtained the pre-computed differential expression statistics from the supplementary materials **(Supplementary Table S2)**. To define a robust drug perturbation signature for downstream integration, we filtered for differentially expressed genes (DEGs) based on an adjusted *P-value* < 0.05 and |log2 FC| ≥ 1.

#### Cell type deconvolution

To estimate the abundance of specific cell populations (e.g., apCAFs) in bulk tissue samples, cell type deconvolution was performed using the web-based EPIC algorithm^78^ (http://epic.gfellerlab.org). Gene expression matrices were normalized to transcripts per million (TPM) and uploaded as non-log-transformed values. To enhance deconvolution accuracy for our specific context, we utilized the ‘Custom Reference’ functionality, constructing a signature matrix based on marker genes identified from our single-cell RNA sequencing analysis. EPIC was then applied to infer the relative proportions of immune and stromal cell subsets within the bulk transcriptomes.

#### Single-cell RNA-seq data acquisition and processing

Raw single-cell gene-expression matrices from early-stage, advanced-stage lung cancer, and normal tissue samples were retrieved from a previously published dataset (GSE[131907]^79^). Data processing and analysis were performed using Python (v.[3.10.16]) and the Scanpy toolkit (v.[1.10.4] ^80^).

For quality control (QC), low-quality cells were filtered based on the following criteria: (1) cells with fewer than 200 detected genes; (2) genes expressed in fewer than 3 cells; and (3) cells with a mitochondrial read percentage greater than 15%. Post-filtering, the data matrix was normalized to a total count of 10,000 reads per cell using the normalized total function, then log-transformed (log1p). The top 2000 highly variable genes (HVGs) were identified using the highly_variable_genes function (flavor=’seurat’). Subsequently, the data were scaled to unit variance and zero as mean using scale, with values exceeding the standard deviation by 10 clipped. Principal Component Analysis (PCA) was performed on the scaled highly variable genes to reduce dimensionality.

#### Cell Type Annotation Using Marker Genes

To characterize the heterogeneity of cancer-associated fibroblasts (CAFs), we annotated specific subtypes—including iCAF, myCAF, apCAF, matrix CAF, cycling CAF, vCAF, eCAF, and imCAF—using canonical marker gene signatures derived from previously published studies ^81–83^. Gene signature scores for each subtype were calculated using the score_genes function in Scanpy, with the marker genes that intersect with our dataset. We assigned each cell to the CAF subtype with the highest module score. This scoring-based assignment was performed to determine the functional identity of fibroblasts at the single-cell level.

#### Single-cell drug response scoring

To quantify the transcriptional response to Cuscuta at single-cell resolution, we projected the bulk-derived drug perturbation signature onto the scRNA-seq manifold. The signature genes were first intersected with the single-cell dataset to filter out undetected features. Module scores for the upregulated *(**S**_up_)* and downregulated (***S****_down_*) gene sets were computed independently using the score_genes function in Scanpy. This algorithm calculates the average expression of a target gene set. It subtracts it from that of a reference set of randomly sampled genes with matched controls, thereby controlling for technical noise. A composite drug response score (***S***_response_) was defined to capture the overall treatment effect by contrasting the upregulation and downregulation signatures:

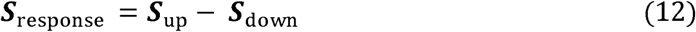

Finally, to facilitate visualization and downstream comparisons, the composite scores were normalized to the range [0, 1] using Min-Max scaling.

### Flow cytometry and immune profiling

The mouse model was established as described above, and the mouse spleens and tumors were dissected on day 10. Single-cell suspensions were prepared by grinding the tissues through a cell strainer in PBS. After centrifugation, the cell pellets were resuspended in Red Blood Cell Lysis Buffer (Cat# HY-K3010, MedChemExpress) and incubated for 10–30 min. The suspension was centrifuged again, the supernatant was discarded, and the cells were washed once with PBS. The resulting cell suspension was stained with FITC anti-mouse CD3 (clone 17A2, Cat# 100203, BioLegend, San Diego, CA, USA) and PE anti-mouse CD8a (clone 53-6.7, Cat# 100707, BioLegend, San Diego, CA, USA) antibodies and analyzed via flow cytometry. Subsequently, APC anti-mouse/human CD11b (clone M1/70, Cat# 101211, BioLegend, San Diego, CA, USA) antibody was used to stain the samples, and the effector cells were detected by flow cytometry.

### Retrospective real-world validation using colorectal cancer electronic medical records

We conducted a retrospective EMR analysis to evaluate whether HerbNetSpace-predicted botanical partners of PD-1/PD-L1-axis blockade were associated with biomarker responses in colorectal cancer. De-identified records from Nanjing Hospital of Chinese Medicine (17,318 patients with colorectal neoplasms; 235,547 encounters; 31 August 2013 to 20 March 2026) were analysed. The NSCLC cohort used for the cancer-context comparison came from the same centre; its limited size (12 patients) motivated the present switch to the CRC cohort as the primary analysis set.

The CRC cohort included 85 patients receiving PD-1/PD-L1 inhibitors (identified via 11 keyword terms). Herbal prescriptions were extracted and standardized; 270 of 475 HerbNetSpace-scored herbs were observed. For each patient–herb pair, the index exposure was the first encounter containing the anchor herb. Baseline tumour markers (CEA, CA19-9, CA72-4 and CA125) were measured within 1 day before or on the index date; follow-up values were taken from the next encounter with overlapping measurements (median interval 27 days, IQR 22–32).

Because nearly all patients received multi-herb prescriptions, we used a clean-control design. An initial conservative Tier 1 set of five herbs was excluded from all control groups; the final Tier 1 set of eight herbs, selected by clinical evidence score, was then used for the main analysis. For each anchor herb, the exposed group was compared with clean controls unexposed to the anchor herb and to the final Tier 1 herbs, using Mann–Whitney U tests. Clinical evidence scores combined −log10(P) with the direction of benefit, and Cliff’s delta served as a sample-size-independent effect-size measure. Cancer-context specificity was tested with Cuscuta chinensis, which the model prioritized for lung cancer but not for colorectal cancer. Laboratory safety was assessed using new-onset hepatic (ALT, AST, GGT, ALP, TBIL, DBIL, TBA) and renal (Crea, Urea, UA, CysC) abnormalities, with herbs showing ALT or AST new-onset abnormality rates below 15% considered to meet the predefined safety threshold.

---

**Fig. S1.**
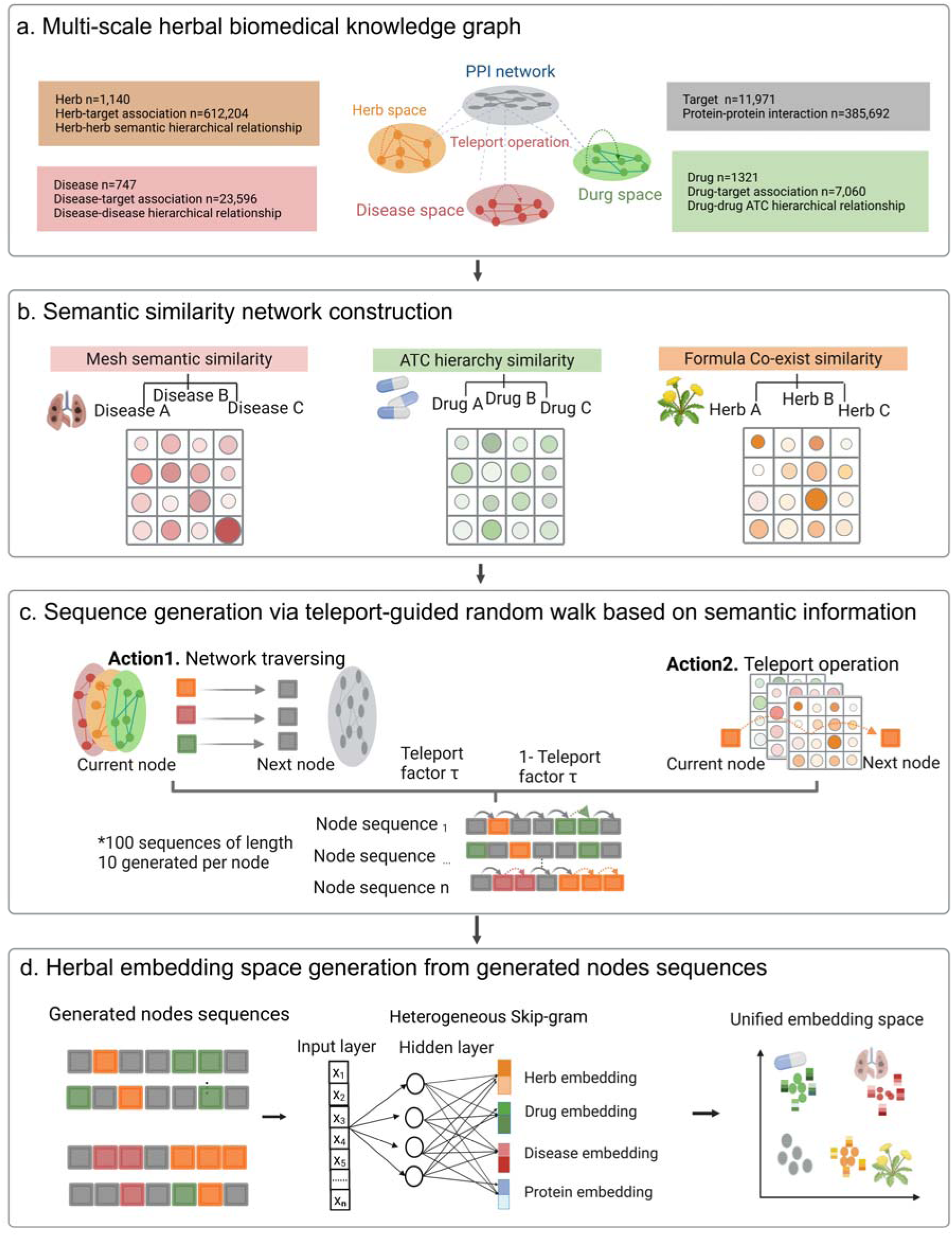
The workflow of the HerbNetSpace framework. **(a)** Construction of the integrated BiomedKG: A comprehensive multidimensional BiomedKG was developed by integrating extensive data on herbal medicines, drugs, diseases, and genes. **(b)** Generation of the semantic similarity network for drug-drug, disease-disease, and herb-herb interactions: For drugs and diseases, semantic similarity was assessed using tree-structured hierarchical annotations. For herbs, similarity was determined by their co-occurrence frequency in clinical prescriptions—the more frequently two herbs co-occur, the higher their semantic similarity. **(c)** Node sequence generation using the semantic-guided random walk algorithm: Semantic-guided random walks on the BiomedKG generate rich sequence data that capture the complex interactions of herbal medicines at both micro- and macro-levels. **(d)** Node embedding learning via the heterogeneous skip-gram model: The generated sequences were input into a heterogeneous skip-gram model to learn unified high-dimensional embeddings for herbal medicines, drugs, and diseases. These embeddings provide essential representations for subsequent tasks.

**Fig. S2.**
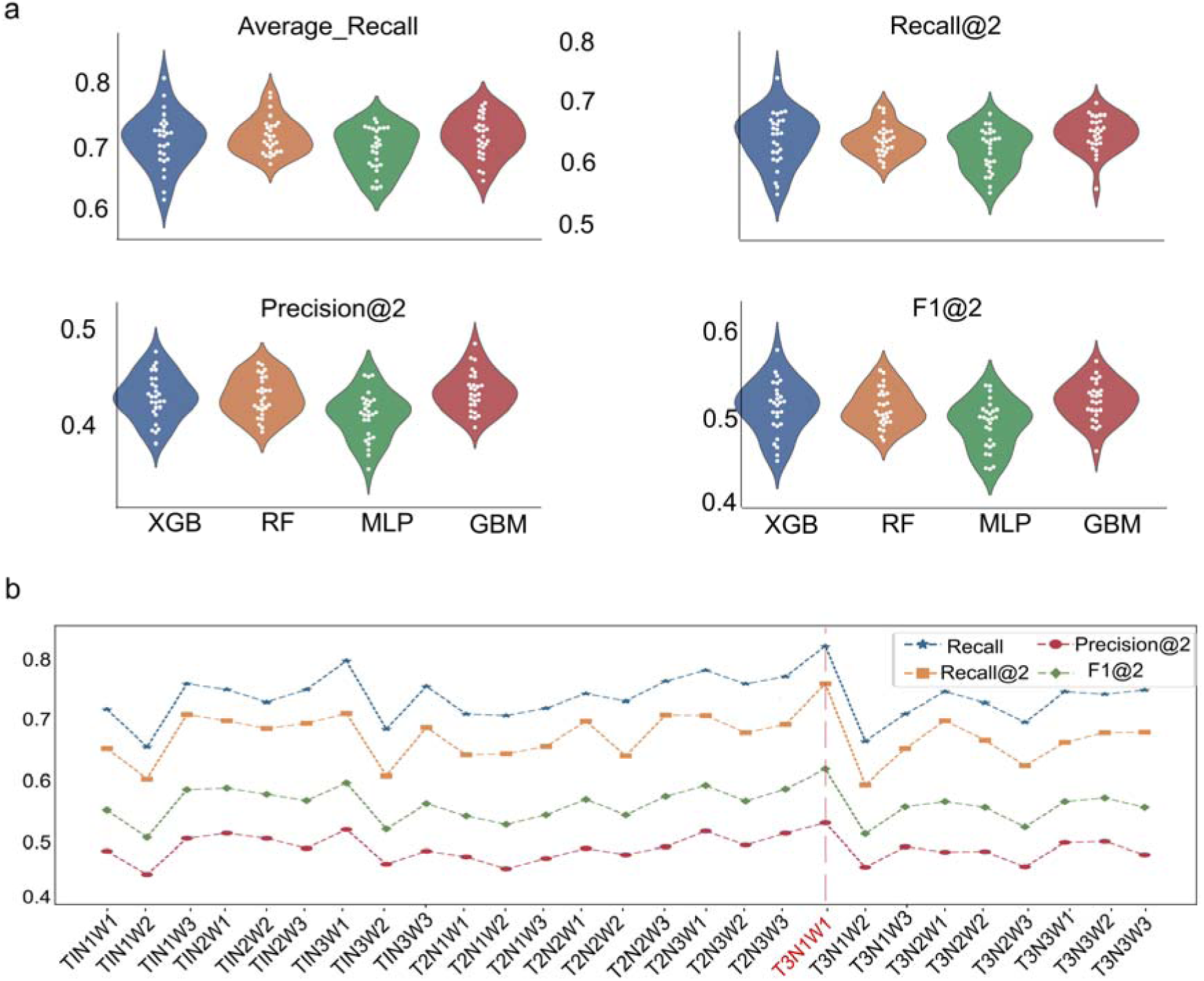
Performance comparison across different machine learning methods for the herb-disease prediction model. **(a)** Performance comparison across different machine learning methods for herb-disease association prediction, using HerbNetSpace-derived embeddings as features. **(b)** Parameter optimization to achieve optimal models for herb-disease association prediction.

**Fig. S3.**
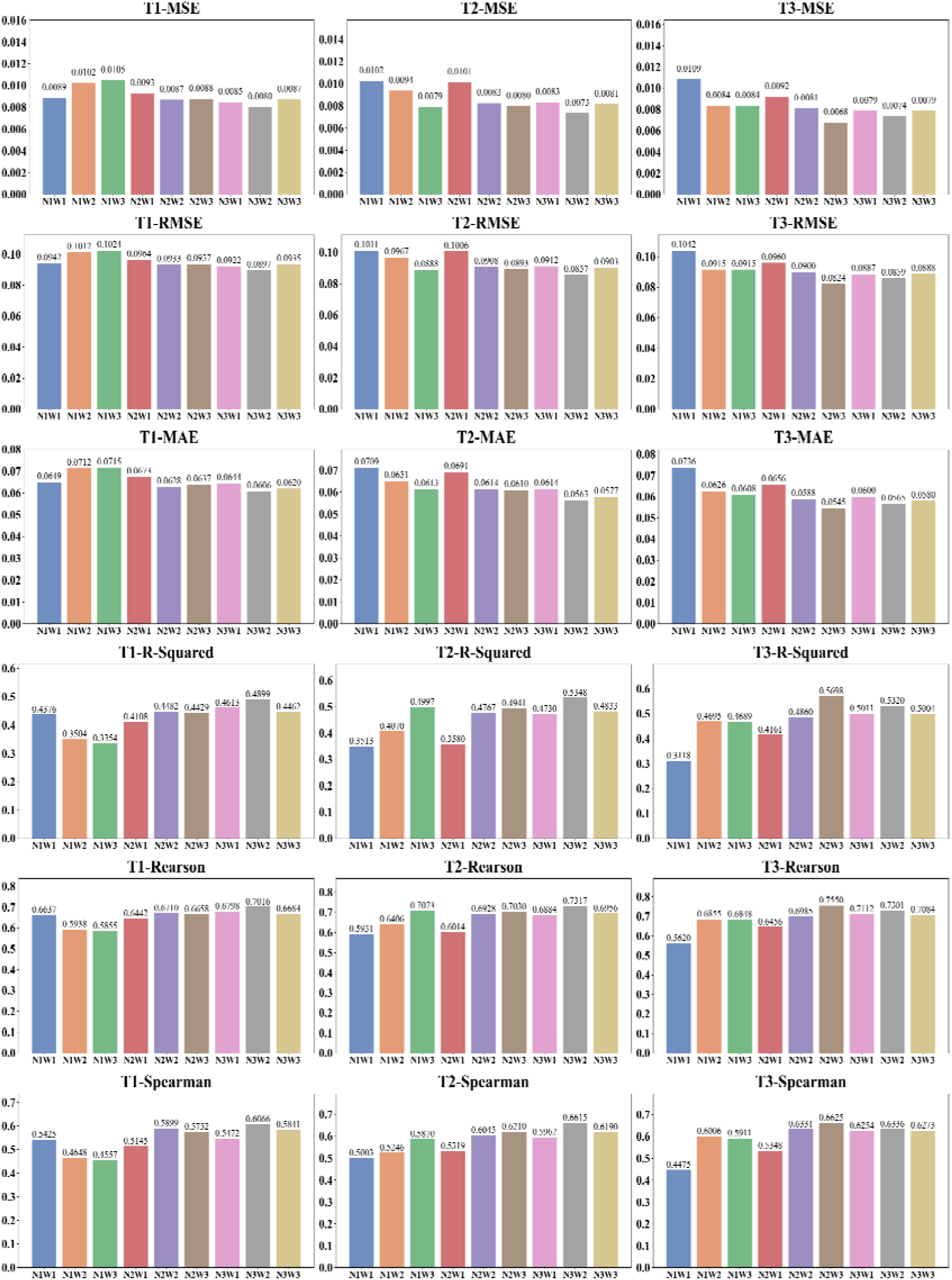
Tuning various parameters for optimal drug combination models.

**Fig. S4.**
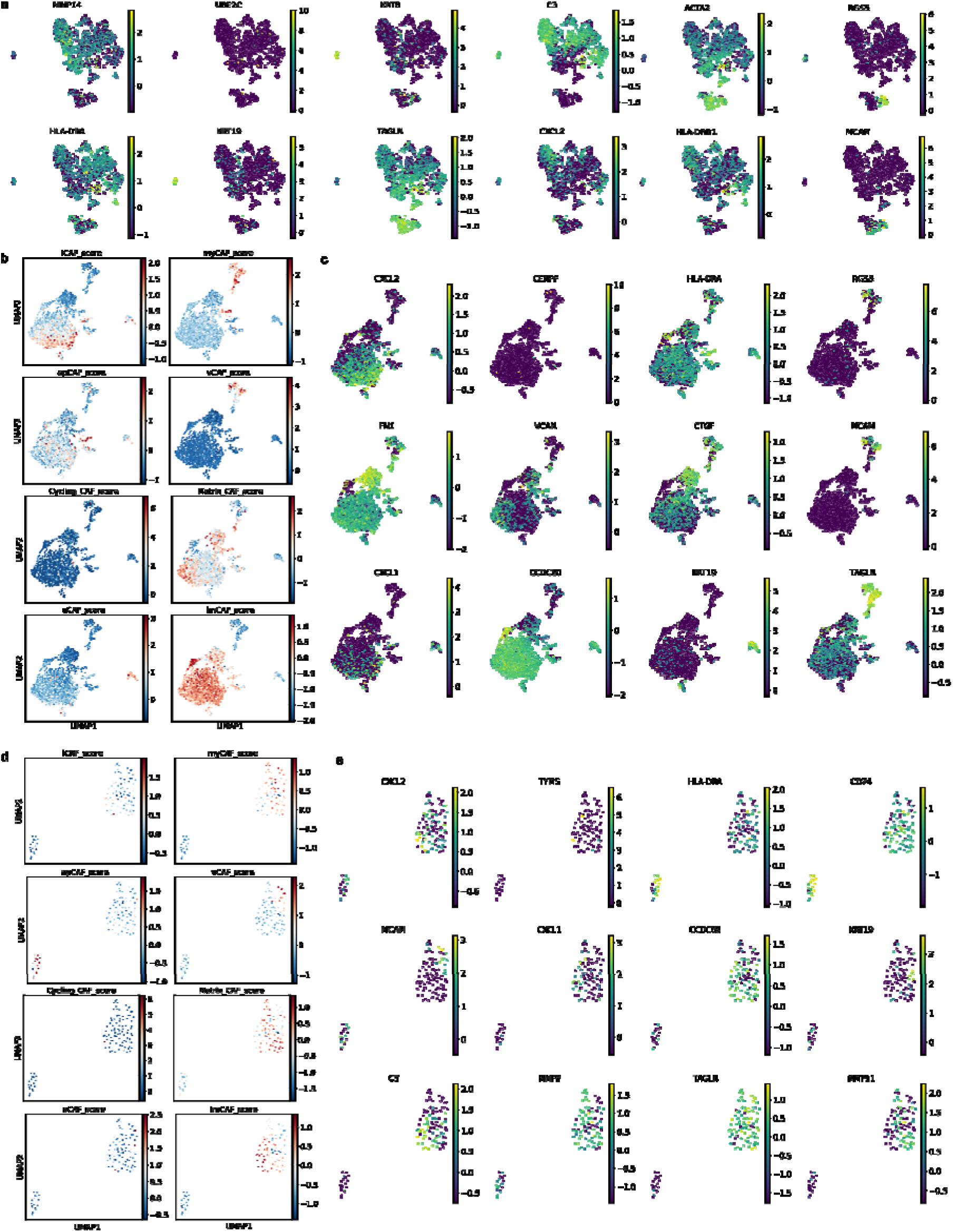
Single-cell atlas of early-stage lung cancer, late-stage lung cancer, and normal lung samples, showing cell type annotation and expression of representative marker genes. **(a)** CAF marker gene expression in early-stage lung cancer. **(b)** Annotation of CAF subtypes in normal lung at the single-cell level. **(c)** Expression of CAF marker genes in normal lung CAF subtypes. **(d)** Annotation of CAF subtypes in late-stage lung cancer at the cellular level. **(e)** Expression of CAF marker genes in late-stage lung cancer CAF subtypes.

